# Direction-aware drug repurposing from inflammation-filtered tissue proteomics in pancreatic NET and PDAC

**DOI:** 10.64898/2026.12.21.775891

**Authors:** Max J Shen, Jennifer Lee, Yan Li, Long Jin, Gopi K Kolluru, Christopher G Kevil, Xinggui Shen

## Abstract

Pancreatic ductal adenocarcinoma (PDAC) and pancreatic neuroendocrine tumors (NETs) differ in cell of origin, clinical course and treatment, yet both are managed with a narrow pharmacological repertoire, and benign pancreatic inflammation remains a confounder for any tissue-derived molecular marker. We performed label-free quantitative proteomics on human pancreatic tissue from four groups, non-tumor pancreas (NT), acute pancreatitis (AP), NET and PDAC (n = 3 per group), and used the resulting matrix for a three-step analysis: differential expression against NT, definition of tumor-specific proteins after excluding all AP-altered proteins, and a direction-aware drug-target screen. Relative to NT, 242 proteins were differentially abundant in AP (142 increased, 100 decreased), 194 in NET (84 increased, 110 decreased) and 113 in PDAC (52 increased, 61 decreased). After removal of inflammation-associated proteins, 140 proteins were NET-specific, 74 PDAC-specific and 12 were shared by both tumors. Enrichment analysis showed concordant loss of pancreatic secretory and gain of collagen-containing extracellular matrix in both tumors, with xenobiotic metabolism, beta-cell, and neuronal projection terms restricted to NET. Querying DrugBank, DGIdb and the Drug Repurposing Hub returned 99 protein-drug pairs for the tumor-specific proteins, of which 17 were direction-concordant (the annotated drug action opposing the measured change), 54 discordant and 28 of unknown direction; 15 of the 17 concordant pairs involved launched drugs. A composite score combining clinical maturity, derived from DrugCentral approval status and indications, proteomic evidence and target relevance, and scaled by a direction factor, prioritized 20 DrugCentral-annotated drugs, including estramustine phosphate (MAP1A), the CFTR modulators capsaicin, ivacaftor and lumacaftor, beta-elemene (MMP9), corticosteroids annotated against PLA2G1B, the taxanes docetaxel and paclitaxel (MAPT) and the proteasome inhibitors bortezomib and carfilzomib (PSMB3), all of which were retained in the top 20 in 100% of random weight re-draws. These results provide an inflammation-controlled proteomic map of the human pancreas and a transparent, direction-aware framework for nominating repurposing candidates, which now require orthogonal and functional validation in larger cohorts.

## 1. Introduction

Pancreatic cancer is already the third leading cause of cancer death in the United States [1] and is projected to become the second by 2040[2]. Pancreatic ductal adenocarcinoma (PDAC) accounts for the large majority of pancreatic malignancies, and most patients present with locally advanced or metastatic disease [3]. Systemic therapy for PDAC still rests on cytotoxic combinations including FOLFIRINOX and gemcitabine plus nab-paclitaxel in the advanced setting [4, 5] and modified FOLFIRINOX after resection [6].

Pancreatic neuroendocrine tumors (NETs) are far less common but their incidence and prevalence have increased substantially over recent decades [7, 8]. They are biologically and clinically distinct from PDAC, are frequently indolent, and are managed according to grade, stage and functional status [9]. The approved systemic repertoire, such as the mTOR inhibitor everolimus [10], the multi-kinase inhibitor sunitinib [11], peptide receptor radionuclide therapy [12] and somatostatin analogues [13], nevertheless remains small, and resistance is common. Both tumor types therefore have an unmet need for additional, mechanistically grounded therapeutic options.

A further difficulty specific to pancreatic tissue is that benign inflammatory disease produces profound molecular changes of its own. Acute pancreatitis is among the most frequent gastrointestinal causes of hospital admission [14], its global burden is substantial and rising [15], and chronic pancreatic inflammation is itself a risk factor for pancreatic cancer [16]. Any molecular feature nominated from tumor tissue without an inflammatory comparator therefore risks capturing tissue injury, immune infiltration or exocrine parenchymal loss rather than neoplasia.

Mass spectrometry-based proteomics measures the effector layer of the genome and is now routinely applicable to clinical tissue [17]. Large proteogenomic efforts have characterized PDAC in depth [18], and genomic studies have defined the recurrent alterations of pancreatic NET, including DAXX/ATRX, MEN1 and mTOR pathway genes [19, 20]; proteomic studies of pancreatic neuroendocrine neoplasms remain comparatively scarce [21]. Direct, like-for-like proteomic comparison of PDAC, NET, inflamed pancreas, and non-tumor pancreas within a single experimental series is rarer still, yet this design permits inflammation-associated changes to be subtracted before candidate targets are nominated.

Drug repurposing offers a pragmatic route from such molecular maps to testable therapeutics, because the pharmacology, formulation and safety profiles of approved agents are already established [22, 23]. Systematic resources now support this: DrugBank and the Drug Gene Interaction Database (DGIdb) catalog drug-target relationships [24, 25], and the Drug Repurposing Hub annotates clinical phase and mechanism of action for thousands of compounds [26]. An important refinement, developed mainly in the transcriptomic setting, is that the *direction* of the perturbation matters: compounds that reverse rather than reinforce a disease signature are more likely to be therapeutically useful [27, 28]. Applying the same logic at the protein level requires knowing both the measured direction of change in the target and the drug’s annotated action on it.

Here we report label-free quantitative proteomics of human pancreatic tissue from four groups (non-tumor pancreas, acute pancreatitis, pancreatic NET and PDAC) and use the resulting protein matrix in a three-stage analysis: (i) differential expression of each disease group against non-tumor pancreas with functional enrichment; (ii) definition of tumor-specific proteins after excluding every protein also altered in acute pancreatitis; and (iii) a direction-aware drug-target screen with multi-evidence scoring, yielding a ranked and stability-tested list of candidate repurposable drugs.

## 2. Results

### 2.1. Study design and Proteomic characterization of pancreatic tissue

Pancreatic tissues from four groups (NT, AP, NET and PDAC; n = 3 per group) were processed in parallel. Proteins were extracted from tissue sections, digested with trypsin, and analyzed by label-free proteomics. The resulting protein matrix fed the three analytical branches summarized in Figure 1A. Hematoxylin and eosin (H&E) staining confirmed the expected morphology of each group. NT showed islets of Langerhans and interlobular ducts. AP showed interstitial hemorrhage and vascular congestion, with an edematous, inflamed interlobular septum. NET showed trabeculae of monotonous tumor cells. PDAC showed irregular infiltrating glands within a desmoplastic stroma (Figure 1B).

**Figure 1.**
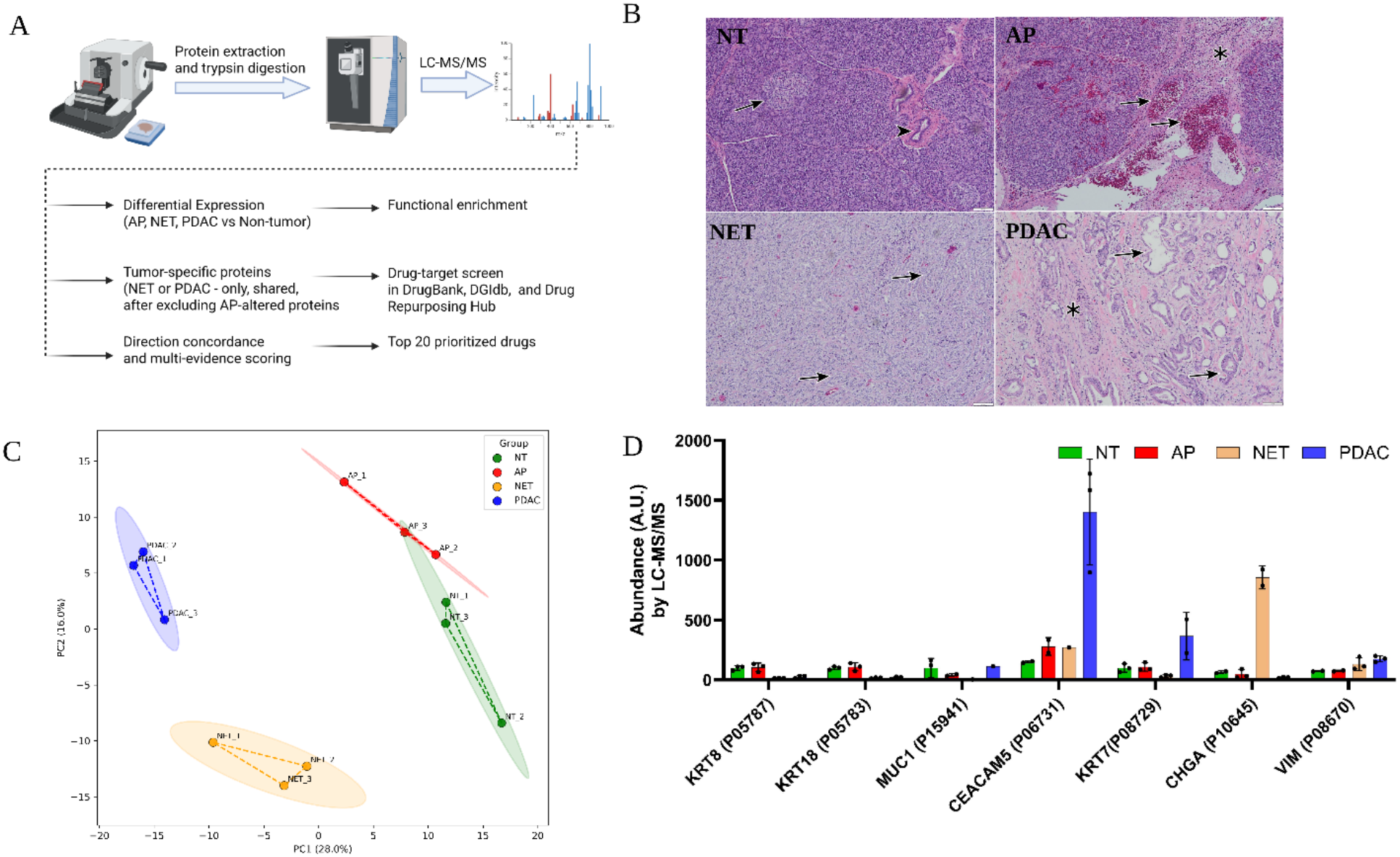
Study design and proteomic characterization of pancreatic tissue from non-tumor pancreas (NT), acute pancreatitis (AP), pancreatic neuroendocrine tumor (NET), and pancreatic ductal adenocarcinoma (PDAC). (A) Workflow. Created in BioRender. Shen, X. (2026) https://BioRender.com/z2l3kna. (B) Representative H&E sections. NT: islet (arrow), interlobular duct (arrowhead). AP: hemorrhage and congestion (arrows), edematous interlobular septum with inflammatory cell infiltration (asterisk). NET: trabeculae of monotonous tumor cells (arrows). PDAC: infiltrating glands (arrows) in desmoplastic stroma (asterisk). Original magnification ×200; scale bar, 50 µm. (C) PCA of the 12 samples on the union of differentially abundant proteins (log2 abundances, no imputation); illustrative of group structure. Ellipses, 95% confidence regions (n = 3 per group). (D) Abundance of selected tumor-associated markers by LC-MS/MS (mean ± SD; dots, quantified replicates; arbitrary units). NT, green; AP, red; NET, tan; PDAC, blue.

After normalization, protein abundance distributions were comparable across all samples, indicating that systematic loading differences had been removed (Figure S1A). Protein identifications numbered 1,326 in NT, 1,272 in AP, 1,241 in NET and 866 in PDAC, with 711 proteins identified in all four groups (Figure S1B). The clinicopathological characteristics of the cases are summarized in Figure S1C: patients with PDAC were substantially older (mean 69.7 years) than those in the NET (39.3 years), NT (29.7 years) and AP (24.3 years) groups, and the sex distribution differed between groups (PDAC, 3/3 male; NET, 2/3 female; NT and AP, 2/3 male). Tumors were staged T1-T3 with N0 or N1 nodal status and Mx in both tumor groups.

Principal component analysis, computed on the union of differentially abundant proteins and therefore illustrative of group structure rather than an independent test of separation, separated the four groups, and replicates clustered within each group, with NT_2 the most dispersed (Figure 1C). PC1 (28.0% of variance) separated PDAC (negative scores) from NT (positive scores), with NET and AP in between. PC2 (16.0%) separated NET (negative scores) from AP and PDAC (positive scores), with NT at intermediate values. The 95% confidence regions of NET and PDAC were separate from all other groups, whereas those of AP and NT overlapped slightly. AP was therefore largely distinct from both NT and the tumor groups, supporting the exclusion of AP-altered proteins when defining tumor-specific changes.

Abundances of selected clinically used tumor-associated markers matched the histologic diagnoses (Figure 1D). The neuroendocrine marker chromogranin A (CHGA) was high in NET and near background in the other groups. CEACAM5 is an established ductal-epithelial antigen in pancreatic cancer and is itself under investigation as a therapeutic target [29], while chromogranin A remains the most widely used circulating neuroendocrine marker despite its limited specificity in pancreatic NET [30]. CEACAM5 was markedly higher in PDAC (approximately 1,400 A.U.) than in all other groups and modestly higher in AP and NET than in NT; the NET value rests on a single quantified replicate, because no values were imputed. KRT7 was higher in PDAC. KRT8 and KRT18 were lower in NET and PDAC than in NT and AP, whereas MUC1 and VIM varied little across groups. These data show that the proteomic dataset reflects tissue type and disease state and is suitable for prioritizing tumor-specific targets and drugs.

### 2.2. Differential protein expression versus non-tumor pancreas

Protein abundance in AP, NET, and PDAC was compared with non-tumor pancreas using a background-based t-test in Proteome Discoverer with Benjamini-Hochberg control of the false discovery rate [31]. Proteins were called differentially expressed (DE) at a Benjamini-Hochberg-adjusted P < 0.05 and |log2 fold change| ≥ 0.585 (1.5-fold).

AP showed the largest proteomic change, with 242 DE proteins: 142 up-regulated and 100 down-regulated, out of 1,354 proteins tested (17.9%). NET had 194 DE proteins (84 up, 110 down; 13.8% of 1,407). PDAC had the fewest, with 113 DE proteins (52 up, 61 down; 8.2% of 1,385)(Figure 2A-C). Intersecting the three differential sets showed that the great majority of changes were group-restricted: 181 proteins were altered only in AP, 140 only in NET and 74 only in PDAC, whereas 34 proteins were shared by AP and NET, 19 by AP and PDAC, 12 by NET and PDAC, and only 8 by all three comparisons (Figure 2D). Repeating the intersection separately for increased and decreased proteins gave the same picture and confirmed that the overlap between the two tumors was carried by concordant rather than opposing changes: all 20 proteins shared by NET and PDAC (12 plus the 8 also altered in AP) changed in the same direction (11 increased, 9 decreased), whereas the overlaps with AP included proteins that changed in opposite directions (Figure S3).

**Figure 2.**
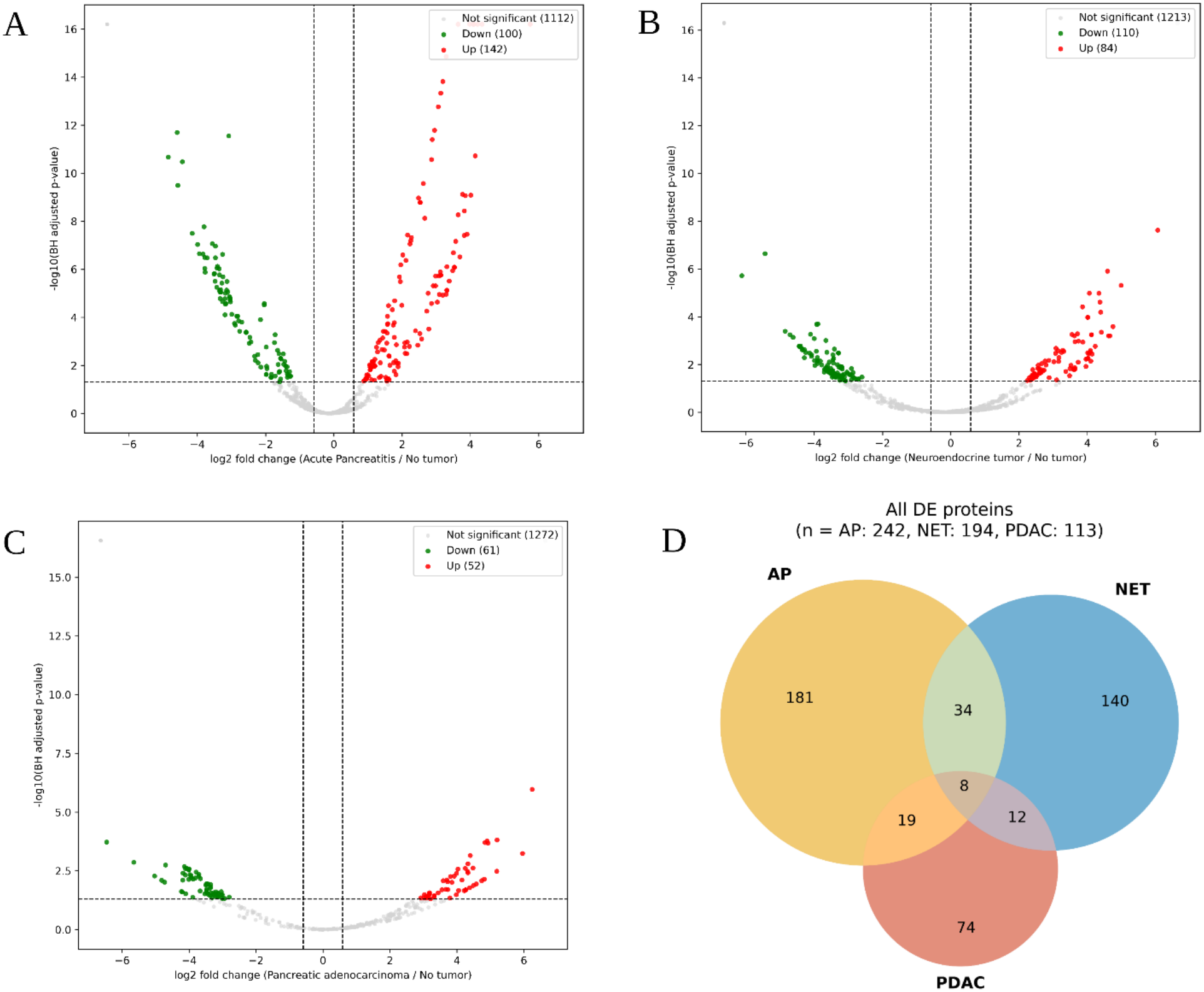
Differential protein expression versus NT. (A-C) Volcano plots for AP, NET and PDAC. Dashed lines: adjusted P = 0.05 (Benjamini-Hochberg) and |log2 fold change| = 0.585 (1.5-fold). Red, increased; green, decreased; grey, not significant. No imputation. (D) Venn diagram of differentially expressed proteins (n = 242, 194 and 113).

### 2.3. Functional enrichment of proteins altered in NET and PDAC

To identify the biological programs behind the tumor-associated proteome changes, over-representation analysis (ORA) was performed separately on the up- and down-regulated proteins from each tumor versus NT comparison (Figure 3) [32–34]. ORA was run on all differentially abundant proteins of each tumor-versus-NT comparison, including proteins that were also altered in AP. The eight most significant terms of each analysis are shown in Figure 3

**Figure 3.**
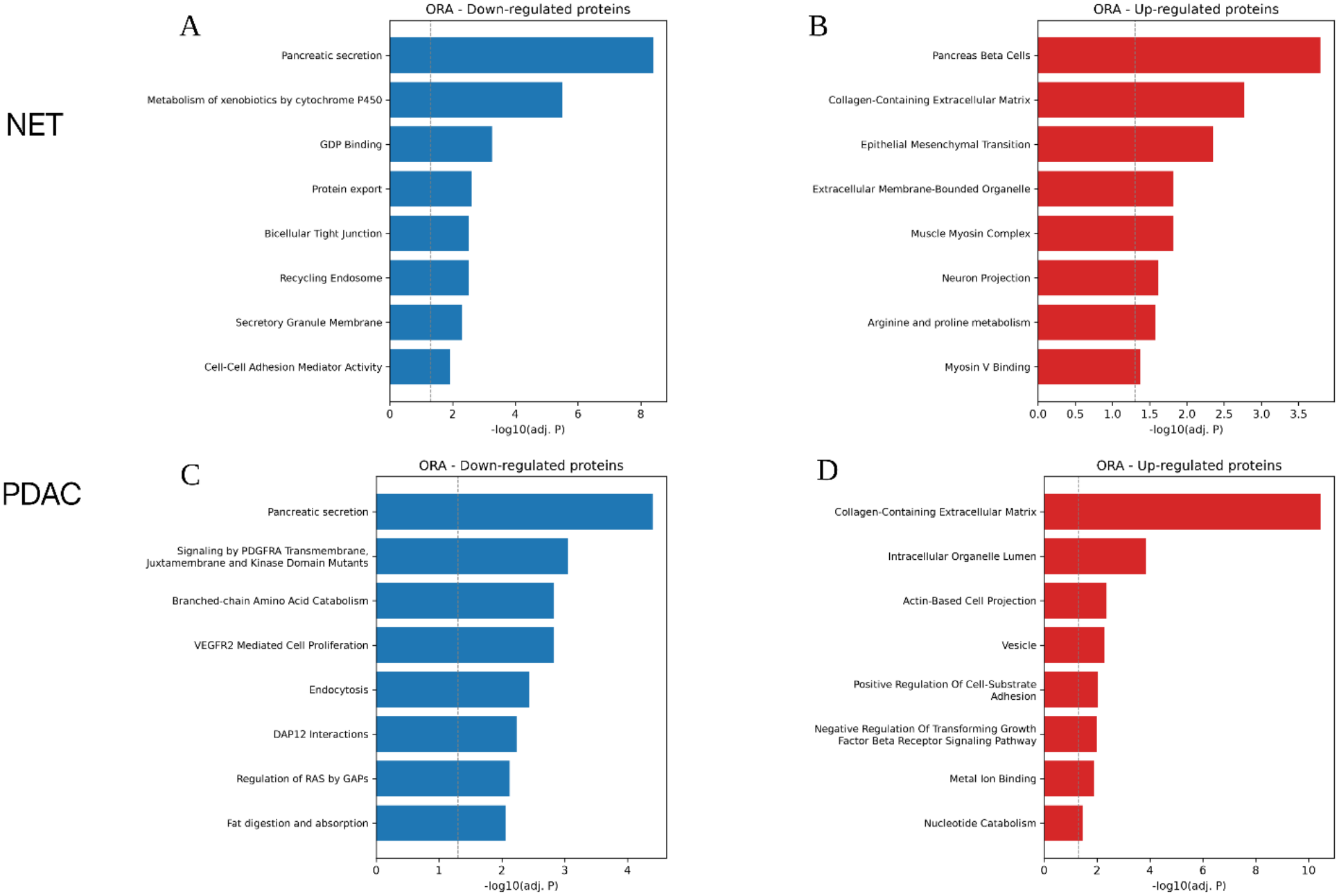
Functional enrichment in NET and PDAC versus NT. Over-representation analysis of all differentially abundant proteins; the eight top terms are shown as -log10 adjusted P (dashed line, 0.05). (A) NET down-regulated, (B) NET up-regulated, (C) PDAC down-regulated and (D) PDAC up-regulated proteins.

In NET, the down-regulated proteins were enriched for pancreatic secretion, xenobiotic metabolism by cytochrome P450, GDP binding, protein export, and tight-junction and cell-cell adhesion components (Figure 3A), while up-regulated proteins were enriched for pancreatic beta-cell identity, collagen-containing extracellular matrix, epithelial-mesenchymal transition, muscle myosin complex and neuron projection (Figure 3B). In PDAC, the down-regulated proteins were enriched for pancreatic secretion, PDGFRA-mutant signaling, branched-chain amino acid catabolism, VEGFR2-mediated cell proliferation, endocytosis, regulation of RAS by GAPs, and fat digestion and absorption (Figure 3C), whereas up-regulated proteins were led by collagen-containing extracellular matrix, intracellular organelle lumen, actin-based cell projection and positive regulation of cell-substrate adhesion (Figure 3D).

Signed over-representation analysis of all three disease groups against non-tumor pancreas showed the gain of extracellular matrix terms in both tumors (Figure S2B,C), together with loss of pancreatic secretion, digestion and glutathione/xenobiotic metabolism terms in NET and of PDGFRA, KIT and RAS signaling terms in PDAC. Acute pancreatitis had a distinct profile (Figure S2A): its up-regulated proteins were enriched for secretory granule and vesicle lumen, acute-phase, inflammatory-response and neutrophil degranulation terms, and its down-regulated proteins for metabolic and biosynthetic processes, mitochondrial matrix and oxidative-stress response terms, rather than for a loss of the secretory program.

Pathway-level analyses that do not depend on a hard significance cut-off gave concordant results. Gene set variation analysis across the Hallmark collection [35, 36], together with the study-defined NET and PDAC signatures, separated tumor from control samples in both comparisons,, although only some sets (the study-defined signatures, angiogenesis and epithelial-mesenchymal transition) did so consistently across replicates (Figures S4A and S5A). Pre-ranked gene set enrichment analysis [37] of the NET ranking returned positive normalized enrichment scores for collagen-containing extracellular matrix, vesicle and neuron projection, and negative scores for pancreatic secretion, drug metabolism, tight junction and apical junction components, glutathione metabolism and metabolism of xenobiotics by cytochrome P450 (Figure S4B). The positive NET terms were supported only close to the permissive FDR threshold (q of about 0.25), whereas the negative terms generally had lower FDR values. The PDAC ranking was led by collagen-containing extracellular matrix and epithelial-mesenchymal transition on the positive side, with pancreatic secretion, endocytosis, vesicle-mediated transport and endoplasmic reticulum membrane on the negative side (Figure S5B). only collagen-containing extracellular matrix and epithelial-mesenchymal transition had very low FDR values (about 10^-4^), and most other terms were weakly supported. The gain of a collagen-rich matrix compartment in both tumors, and most markedly in PDAC, is consistent with the extensive remodeling of the pancreatic extracellular matrix described in proteomic analyses of PDAC progression [38] and with the central role attributed to the desmoplastic stroma in this disease [39].

Overall, both tumor types lost proteins of normal exocrine function (pancreatic secretion) and gained proteins tied to the extracellular matrix. NET additionally showed an islet-related signature (pancreas beta cells), consistent with its endocrine origin. PDAC showed the strongest matrix signature, consistent with the desmoplastic stroma seen in Figure 1B.

### 2.4. Definition of tumor-specific proteins

To separate neoplasia-associated changes from those attributable to pancreatic inflammation, every protein differentially abundant in AP versus NT was removed from the two tumor sets. This yielded 140 NET-specific proteins (83 decreased, 57 increased), 74 PDAC-specific proteins (44 decreased, 30 increased) and 12 proteins altered in both tumors but not in AP (8 decreased, 4 increased) (Figure S6A). Because the absence of a significant change in AP (n = 3 per group) does not prove the absence of any change, “tumor-specific” here means “not significantly altered in AP”.

All 12 proteins shared by the two tumors changed in the same direction and with similar magnitude in NET and PDAC (Figure S6B), with similar magnitude for most (within about one log2 unit), except MYH11, GP2 and SPINK1, whose changes were about two log2 units larger in PDAC. The four increased proteins were MYH11, NUDT5, FBLN2 and DPYS; the eight decreased proteins were CYRIA, CYRIB, ANP32B and the acinar and ductal products CEL, CELA3B, PNLIP, GP2 and SPINK1. Several of these have independent pancreatic relevance: variable-number tandem repeat mutations in CEL cause a syndrome of diabetes with exocrine pancreatic dysfunction [40], and germline variants in SPINK1 are an established susceptibility factor for chronic pancreatitis [41]. Of the 12 shared proteins, only CEL and PNLIP carried at least one approved drug annotation.

### 2.5. Druggability of the tumor-specific proteins

The 226 tumor-specific proteins (140 NET-only, 74 PDAC-only, and 12 shared) were screened against DGIdb [25] and each protein was assigned a druggability tier (Figure 4A). A minority of proteins had an annotated drug interaction. In total, 49 proteins (21.7%) were Tier 1, with at least one approved drug, and 21 (9.3%) were Tier 2, with investigational or other interactions only. The remaining 156 proteins (69.0%) were Tier 3, with no annotated interaction. The tier distribution was similar for NET-only and PDAC-only proteins, and most of the 12 shared proteins fell in Tier 3.

**Figure 4.**
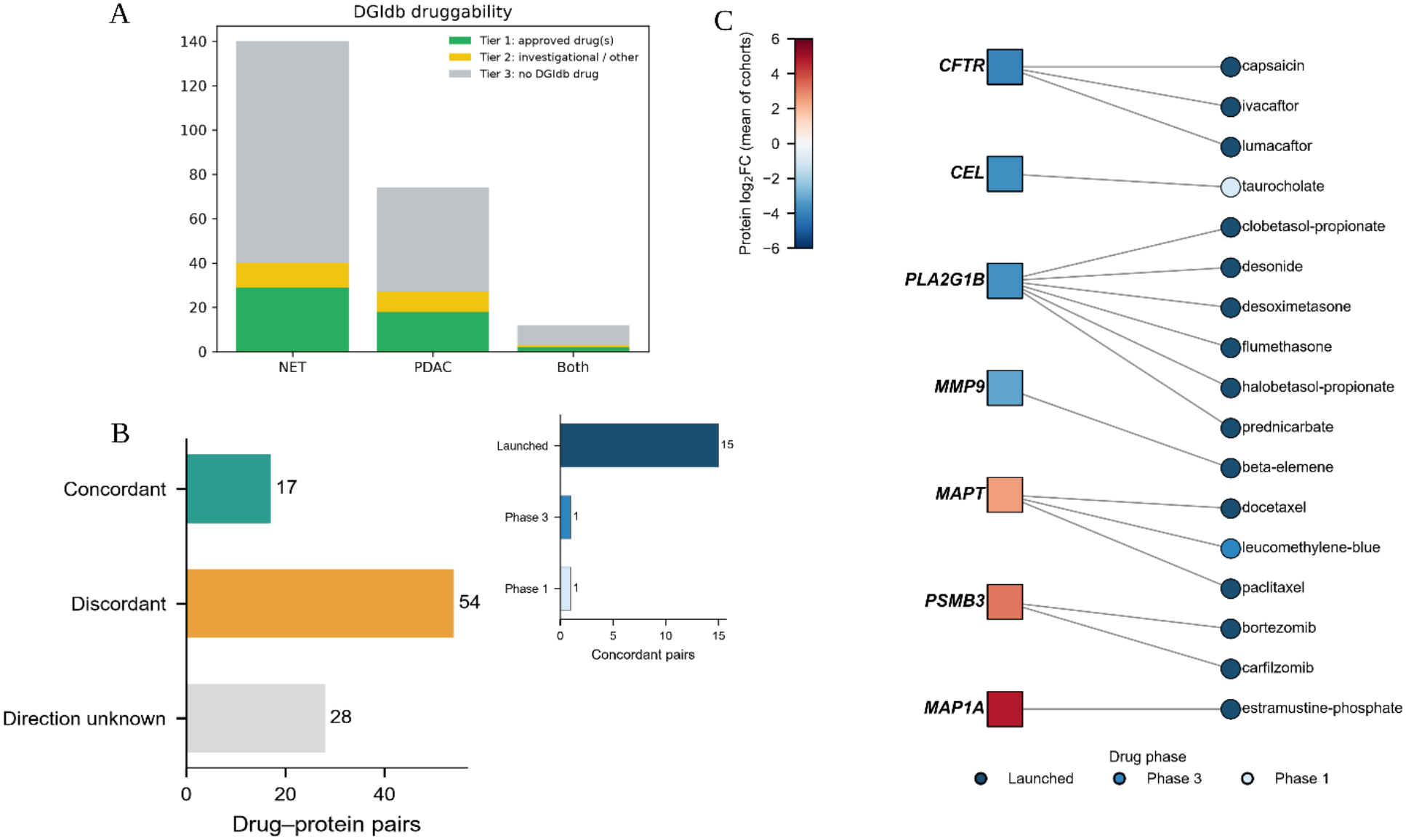
Druggability and direction-aware drug-target matching of tumor-specific proteins. (A) DGIdb druggability tiers of the 226 tumor-specific proteins (NET-only, PDAC-only, both): Tier 1, approved drug; Tier 2, investigational or other interaction; Tier 3, none. (B) Direction of the 99 protein-drug pairs (concordant, drug action opposes the measured change; discordant, reinforces it; unknown, no annotated mechanism). Inset, highest clinical phase of the 17 concordant pairs. (C) Network of concordant pairs. Squares, proteins (mean log2 fold change versus NT; blue, decreased; red, increased). Circles, drugs (shaded by clinical phase).

Restricting to DrugBank annotations [24], 16 NET-specific proteins, 12 PDAC-specific proteins and 2 proteins shared by both tumors had at least one documented drug interaction (Figure S7). Among the 15 NET-specific proteins shown (Figure S7), MAP1A, GPD1, VWF, MAPT and CPE were increased, whereas C4BPA, PREP, MMP9, FBP2, PLA2G1B, SERPING1, CFTR, GSTA1, GSTA2 and AMY2A were decreased; PLA2G1B and CFTR carried the largest numbers of approved drugs. Among PDAC-specific proteins, UTRN, QPCT, JCHAIN and FSCN1 were increased and SF3B1, HRAS, NRAS, LTA4H, ATP2A2, MAP2, ACAT1 and PSMB5 decreased. The two proteins shared by both tumors, CEL and PNLIP, were decreased in each.

Ranking approved drugs by the number of differentially abundant proteins they engage identified seven agents with two tumor-specific targets each: glutathione disulfide and deoxycholic acid (GSTA1 and GSTA2), estramustine (MAP1A and MAP2), sulfasalazine (ACAT1 and PLA2G1B), zinc chloride and zinc sulfate in unspecified form (both C4BPA and JCHAIN), and captopril (LTA4H and MMP9) (Figure S8B). The corresponding bipartite network showed that the most densely annotated proteins are connected through a small number of promiscuous hub compounds, notably the zinc salts, glutathione and sulfasalazine (Figure S9), a pattern that reflects the annotation structure of the underlying databases as much as any specific biology.

### 2.6. Direction-aware matching of drugs to tumor-specific proteins

Drug-target annotation alone does not indicate whether a compound would push a protein further from, or back toward, its non-tumor state. We therefore classified every retrieved protein-drug pair by comparing the annotated mechanism of action of the drug with the measured direction of change of its target. Of 99 pairs, 17 were concordant. The annotated drug action opposed the observed change in protein abundance and was therefore potentially corrective. 54 were discordant, and 28 could not be classified because the mechanism of action was not annotated (Figure 4B). Among the 17 concordant pairs, 15 involved launched drugs, 1 involved a phase 3 compound, and 1 involved a phase 1 compound (Figure 4B, inset). The pair-level matrix of drug against their differentially abundant proteins, with the log2 fold change of each target protein in NET and PDAC shown above the matrix, is given in Figure S10.

The concordant pairs resolved into a compact bipartite network built on seven target proteins (Figure 4C). Decreased targets were CFTR (capsaicin, ivacaftor, lumacaftor), CEL (taurocholate), PLA2G1B (clobetasol propionate, desonide, desoximetasone, flumethasone, halobetasol propionate, prednicarbate) and MMP9 (beta-elemene); increased targets were MAPT (docetaxel, leucomethylene blue, paclitaxel), PSMB3 (bortezomib, carfilzomib) and MAP1A (estramustine phosphate).

### 2.7. Prioritization of DrugCentral-annotated drug for tumor-specific proteins

To rank drug against the tumor-specific proteome, DrugCentral annotations were applied to link tumor-specific proteins to drugs, and then each drug-target pair was scored using a composite score (0-100). The score combines three components. Clinical maturity (C) was scored disease-aware from DrugCentral approval status and indications. Proteomic evidence (P) reflected the magnitude and significance of the target’s change versus NT, with a bonus for proteins altered in both tumors in the same direction. Target relevance (T) reflected the target’s biological relevance. A direction factor (D) compared the DrugCentral action type of each drug with the direction of change of its target: 1.0 for concordant, 0.5 for unknown and 0.0 for discordant. A drug whose action would push the protein further from its non-tumor state therefore could not rank (Figure 5A).

**Figure 5.**
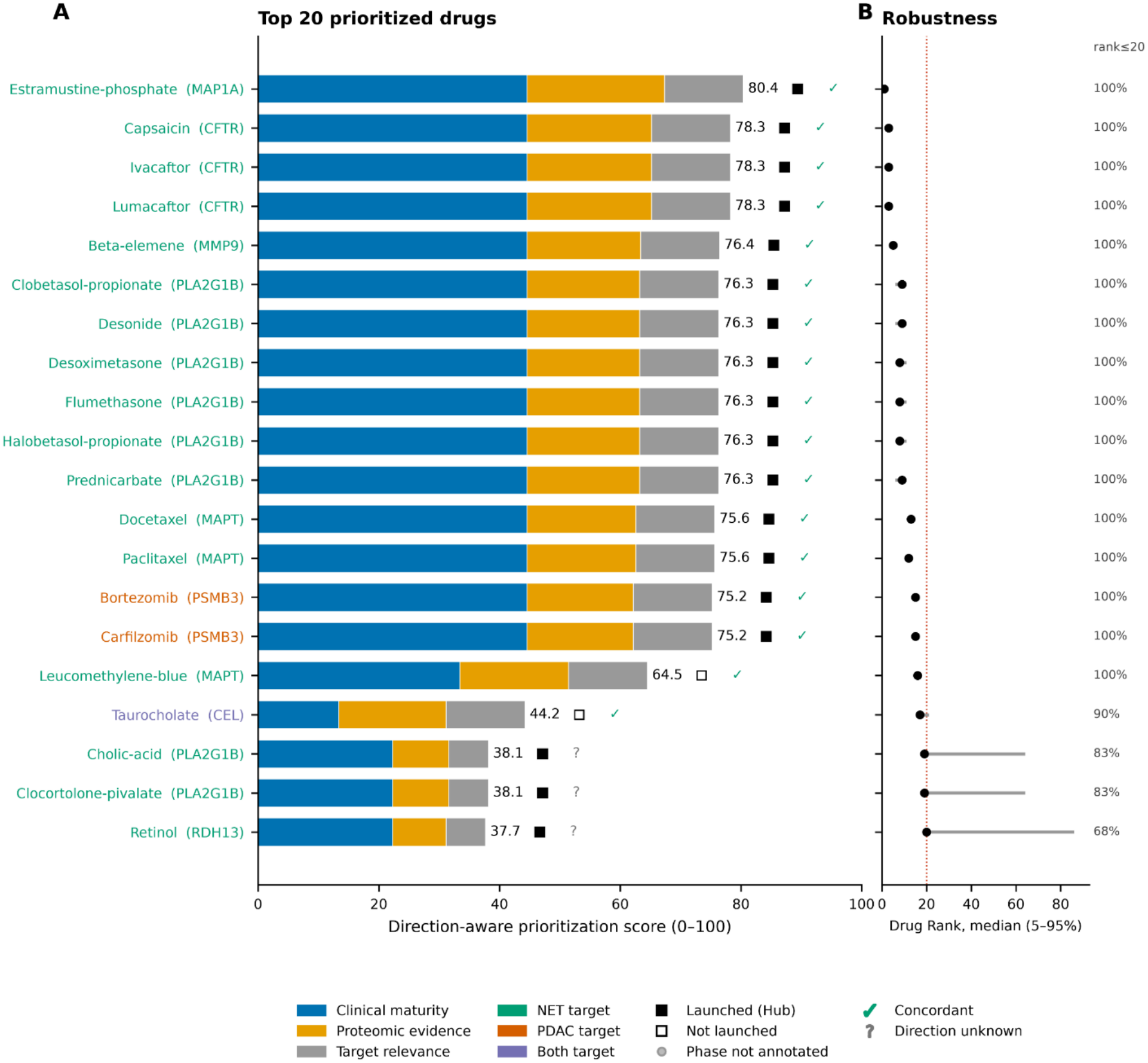
Prioritization of drugs annotated in DrugCentral. (A) Top 20 drugs by composite score (0-100), stacked by clinical maturity, proteomic evidence and target relevance. Filled square, launched; open square, not launched; check mark, concordant; question mark, direction unknown. Label color: NET (green), PDAC (orange), both (purple). (B) Robustness over 1000 random re-draws of component exponents: median rank (dot), 5-95% range (line), and percentage of re-draws in the top 20 (100% for 16 drugs).

The top 20 included 17 concordant pairs and the three highest-scoring direction-unknown pairs (cholic acid, clocortolone pivalate, and retinol). Scores ranged from 37.7 to 80.4. Estramustine phosphate (MAP1A) ranked first (80.4), followed by capsaicin, ivacaftor and lumacaftor (CFTR; 78.3 each) and beta-elemene (MMP9; 76.4). Next came six PLA2G1B-targeting corticosteroids (76.3 each), docetaxel and paclitaxel (MAPT; 75.6) and bortezomib and carfilzomib (PSMB3; 75.2). These 15 launched drugs formed a tight upper tier (75.2-80.4). Leucomethylene blue (MAPT; 64.5) and taurocholate (CEL; 44.2) scored lower because they are not launched, and the three direction-unknown pairs (37.7-38.1) scored lowest because of the halved direction factor.

The ranked drug map onto tumor type, which is the basis for stratified treatment. Most prioritized drugs acted on NET-specific targets (MAP1A, CFTR, MMP9, PLA2G1B, MAPT and RDH13). Bortezomib and carfilzomib acted on the PDAC-specific target PSMB3, and taurocholate acted on CEL, which was altered in both tumors. Drugs sharing a target scored near-identically, so the ranking mainly separates targets rather than drugs of the same target. The ranking was robust to the component weights: 16 of the 20 drugs remained in the top 20 in 100% of 1,000 random re-draws taurocholate in 90% and the three direction-unknown drugs in 83%, 83% and 68% (Figure 5B). Because direction concordance largely fixes membership of the top-20 list, this test shows insensitivity to the exponent weights only, not to the direction factor or to the component definitions.

## 3. Discussion

This study provides a side-by-side proteomic comparison of non-tumor pancreas, acute pancreatitis, pancreatic NET and PDAC, and uses the inflammatory group explicitly as a filter rather than as a second disease of interest. Three findings emerge. First, both tumor types are characterized by a large-magnitude loss of the pancreatic exocrine secretory program and a coordinated gain of collagen-rich extracellular matrix, while the terms that distinguish them, beta-cell identity and neuron projection in NET, actin-based projections and cell-substrate adhesion in PDAC, are consistent with their respective cells of origin. Second, excluding every protein that also changed in acute pancreatitis removed roughly a fifth of the NET differential set (42 of 194 proteins) and a quarter of the PDAC differential set (27 of 113 proteins), underscoring how much of a tumor-versus-normal comparison in the pancreas can be explained by changes that inflammation alone can produce. Third, when the surviving tumor-specific proteins were matched to annotated drugs with the direction of change taken into account, only a small fraction of the retrieved pairs (17 of 99) were directionally corrective, and these converged on seven proteins.

The dominance of decreased acinar and digestive enzymes in both tumors deserves careful interpretation. Proteins such as CEL, CELA3B, PNLIP, GP2, SPINK1 and AMY2A are products of the exocrine parenchyma, and tumor tissue necessarily contains less of that parenchyma than non-tumor pancreas. A substantial part of the shared signature is therefore likely to reflect replacement of acinar tissue by tumor and stroma (a cellular-composition effect) rather than regulation within tumor cells. The same caution applies to the extracellular matrix terms, which are expected to increase as the stromal fraction increases. This does not make the observations uninformative: compositional shifts are real features of the diseased organ, loss of pancreatic amylase has been associated with both pancreatic cancer and chronic pancreatitis in epidemiological work [42], and the matrisome remodelling seen here is consistent with dedicated extracellular matrix proteomic studies [38, 39]. It does mean that tissue-composition effects and tumor-cell-intrinsic regulation cannot be separated in bulk tissue without orthogonal measurements such as immunohistochemistry, laser-capture microdissection or single-cell analysis.

Among the prioritized candidates, several have a coherent biological rationale. CFTR, decreased in the NET-specific set, is the target of the approved potentiator ivacaftor and the corrector lumacaftor [43, 44]; reduced CFTR function in the pancreas is linked to pancreatitis [45], and CFTR has been reported to act as a tumor suppressor in intestinal epithelium [46], so a restorative pharmacology is at least directionally sensible. MAPT, increased in the NET-specific set, is the canonical target through which tau expression modulates sensitivity to microtubule-stabilizing agents [47, 48], and estramustine phosphate (the highest-scoring drug) acts on microtubule-associated proteins rather than on tubulin alone [49]. The proteasome inhibitors bortezomib and carfilzomib [50] reached the shortlist through a proteasome subunit target, and the natural sesquiterpene beta-elemene, matched here to MMP9 [51, 52], has been shown to sensitize pancreatic cancer cells to bortezomib by enhancing proteasome inhibition [53], an interaction that the present analysis nominates independently through two separate targets. Capsaicin, matched to CFTR, has documented pro-apoptotic activity in pancreatic cancer models [54], and sulfasalazine, which appeared as a two-target hub, has well-described anti-tumor activity through xCT inhibition in several cancers [55].

Other matches illustrate the limits of annotation-driven scoring. Six topical corticosteroids reached nearly identical scores purely because they share a single annotated interaction with PLA2G1B, a secreted pancreatic phospholipase whose physiological roles lie mainly in lipid absorption and metabolic regulation [56]; they are not interchangeable with a target-specific agent, their pharmacokinetics make pancreatic exposure implausible, and their appearance as six separate entries inflates the apparent density of evidence for that target. Similarly, the direction-concordance call for PLA2G1B and MMP9 ( both decreased proteins matched to compounds usually annotated as inhibitors) should be re-examined manually against the source annotations, because mechanism-of-action fields in drug databases are coarse, sometimes target-class rather than target-specific, and were unavailable altogether for 28 of the 99 pairs. Taken together, the concordance analysis should be read as a filter that removes clearly counterproductive matches, not as evidence of activity.

More broadly, the approach taken here transfers to the protein level a principle established in transcriptomic repurposing, namely that reversal of a disease signature, rather than mere target engagement, is the property worth selecting for [27, 28]. Working with proteins has the advantage of measuring the molecular species that drugs actually bind, and the disadvantage of much sparser coverage: between 866 and 1,326 proteins were identified per group here, so most of the druggable proteome was never observed. The resources used DrugBank, DGIdb and the Drug Repurposing Hub [24–26], are also unevenly populated, with well-studied proteins carrying disproportionately many annotations, which biases any count-based ranking toward familiar targets. The robustness analysis in Figure 5B shows only that the 16 highest-ranked drugs are insensitive to the weighting of the three score components (the four lowest-ranked were retained in 68-90% of re-draws); it cannot compensate for bias in the evidence those components summarize.

The principal limitations of this study are the small sample size (n = 3 per group), the absence of an independent validation cohort, and marked demographic imbalance between groups: patients with PDAC were on average four decades older than those in the AP group and were all male, so age- and sex-associated proteomic differences cannot be separated from disease-associated ones. Proteome depth was modest and differed between groups, notably lower in PDAC (866 proteins) than in non-tumor pancreas (1,326), which will tend to reduce power in the PDAC comparison specifically, and may contribute to the smaller number of PDAC differential proteins. All drug nominations are computational and rest on third-party annotation; none has been tested experimentally here, no pharmacokinetic or tissue-exposure considerations were applied in the scoring, and no assessment of toxicity or of the therapeutic window was attempted. Finally, the tumor groups were not stratified by grade, functional status or treatment history, all of which influence the pancreatic proteome.

Several next steps follow directly. Orthogonal confirmation of the tumor-specific proteins by immunohistochemistry or targeted mass spectrometry in a larger, demographically matched cohort would establish which changes survive beyond this discovery series. Microdissected or single-cell measurements would resolve the composition question. Finally, the ranked list in Figure 5A is small enough for direct experimental triage in pancreatic NET and PDAC model systems, where direction-concordance can be tested as an explicit hypothesis: candidates that restore the measured protein phenotype should outperform matched discordant compounds if the premise of the screen holds.

## 4. Materials and Methods

### 4.1. Patients and tissue samples

Pancreatic tissue specimens were obtained from LSU Health Shreveport/hospital Pathology Department between 2013 and 2018. The cohort comprised non-tumor pancreas (NT; histologically normal pancreas from resections for benign disease or tumor-distant tissue), acute pancreatitis (AP), well-differentiated pancreatic neuroendocrine tumors (NET) and pancreatic ductal adenocarcinoma (PDAC), with three cases per group (12 samples in total). Diagnoses were confirmed by a pathologist on hematoxylin and eosin-stained sections, and representative sections of each group are shown in Figure 1B. Tumor stage was recorded according to the UICC/AJCC TNM classification. Clinicopathological characteristics are summarized in Figure S1C. The study was conducted in accordance with the Declaration of Helsinki and approved by LSU Health Shreveport IRB Institutional Review Board, 00000178 IRB, FWA 000000653.

### 4.2. Protein extraction and digestion

Formalin-fixed, paraffin-embedded (FFPE) tissue sections (10 µm thick) were used for protein extraction with the Qproteome FFPE Tissue Kit (QIAGEN, Cat#37623), following the manufacturer’s instructions. Briefly, tissue sections were deparaffinized using xylene, followed by sequential ethanol washes to remove residual paraffin and organic solvent. Tissue pellets were subsequently subjected to protein extraction using the kit-provided extraction buffer and homogenized with lysing matrix D by using a FastPrep-24 5G homogenizer (MP Biomedicals). Following centrifugation (14,000 × g, 15 min, 4°C), the supernatants were collected, and protein concentrations were determined by Bradford assay. 30 micrograms of protein from each sample were loaded onto an SDS-PAGE gel, and then stained with Imperial Protein Stain. The Gel lanes were cut into 2mm X 2mm cubes and trypsin digested, followed by disulfide bond reduction with dithiothreitol and cysteine alkylation with iodoacetamide, according to the manufacturer’s protocol of the Thermo Scientific™ Gel Tryptic Digestion kit (Cat#89871). The digested peptides were vacuum-dried and stored in -20 degree until LC-MS/MS analysis [57].

### 4.3. Liquid chromatography-tandem mass spectrometry[58]

The dried peptides were resolved in the LC/MS grade water with 0.1% (v/v) formic acid, followed by untargeted discovery proteomics analysis. This LC-MS/MS analysis was carried out using an Ultimate 3000 RSLCnano system connected to an Orbitrap Exploris 480 mass spectrometer. The digested peptides (5.0 µl) were loaded onto a trap column (PepMap C18, 2 cm × 100 μm, 100 Å) at a flow rate of 20 μl/min using 0.1% formic acid, and separated on an analytical column (EasySpray 50 cm × 75 μm, C18 1.9 μm, 100 Å) with a flow rate of 300 nl/min with a linear gradient of 5 to 45% solvent B (100% ACN, 0.1% formic acid) over a 120 min gradient. Both precursor and fragment ions were acquired in the Orbitrap mass analyzer. Precursor ions were acquired in m/z range of 375-1500 with a resolution of 120,000 (at m/z 200). Precursor fragmentation was carried out using the higher-energy collisional dissociation method using normalized collision energy (NCE) of 32. The fragment ions were acquired at a resolution of 150,000 (at m/z 200). The scans were arranged in top-speed method with 3 sec cycle time between MS and MS/MS. Ion transfer capillary voltage were maintained at 2.1 kV.

### 4.4. Protein identification and label-free quantification[59]

Raw files were processed with Proteome Discoverer version 3.2 (Thermo Fisher Scientific) using CHIMERYS search engine against a species-specific FASTA database (Human sapiens, taxonomy ID 9606). Search parameters were trypsin specificity with up to two missed cleavages, carbamidomethylation of cysteine as a fixed modification, and oxidation of methionine, phosphorylation of serine, threonine, and Tyrosine as variable modifications, with precursor and fragment tolerances of 10 ppm and 0.02 Da. Peptide-spectrum matches and proteins were filtered at a 1% false discovery rate (FDR). Label-free quantification was based on precursor ion intensity, with normalization to total peptide amount.

### 4.5. Differential expression and multivariate analysis

Differential abundance was assessed in Proteome Discoverer 3.2, comparing each disease group (AP, NET, PDAC) with NT pancreas using a t-test (background-based) and the Benjamini–Hochberg procedure[31]. Proteins with an adjusted P < 0.05 and |log2 fold change| ≥ 0.585 (1.5-fold) were called differentially abundant. Principal component analysis was performed on the union of differentially abundant proteins across the three comparisons, using log2-transformed normalized abundances of all 12 samples. Each protein was standardized to zero mean and unit variance before PCA. Overlaps between the three differential sets were computed overall and separately for increased and decreased proteins.

### 4.6. Functional enrichment

Over-representation analysis was performed separately for the up- and down-regulated proteins of each comparison. Gene Ontology [32] and KEGG [33] were tested with g:Profiler-official 1.0.0 [34]. Enrichr via GSEApy 1.3.2 [60] was used for GO biological process 2023, KEGG 2021 human, and MSigDB Hallmark 2020[36]. Multiple testing was controlled by the Benjamini–Hochberg procedure, and terms with adjusted P < 0.05 were considered significant. Gene set variation analysis [35] was applied to the Hallmark collection. Proteins quantified in fewer than 70% of samples were removed, no values were imputed, and scores were z-scored by row for display. Pre-ranked gene set enrichment analysis [37] was run in GSEApy on the NET- and PDAC-specific proteins, ranked by sign(log2FC) × −log10(adjusted P), with 1,000 permutations (seed 42) against the six libraries above (gene sets of 5–500 genes). Gene sets were reported by normalized enrichment score, with FDR q < 0.25 as the significance threshold.

### 4.7. Definition of tumor-specific proteins

Proteins differentially abundant in AP versus NT were removed from the NET and PDAC differential sets. The remaining proteins were classified as NET-specific, PDAC-specific or shared by both tumors, and were carried forward to the drug-target analysis.

### 4.8. Drug-target screen and direction concordance

Tumor-specific proteins were queried against DrugBank version 5.1.22 [24] and DGIdb 5.0.10 [25], and drug-level annotation of clinical phase and mechanism of action was taken from the Drug Repurposing Hub 20200324 [26]. Proteins were tiered by DGIdb evidence as Tier 1 (at least one approved drug), Tier 2 (investigational or other interaction only) or Tier 3 (no annotated interaction). For each protein-drug pair, the annotated direction of drug action on the target was compared with the measured direction of change of that protein relative to non-tumor pancreas: pairs in which the drug action opposed the measured change were classified as concordant, pairs in which it reinforced the change as discordant, and pairs without an annotated mechanism of action as direction-unknown.

### 4.9. Composite prioritization score and stability analysis

Drug approval status and indications were obtained from DrugCentral (2023-11-01). Drug–protein pairs were scored as 100 × D × C^0.45 × P^0.23 × T^0.33, a weighted geometric product of clinical maturity (C), proteomic evidence (P), target relevance (T) and a direction factor (D); each component was bounded to 0.05–1. C reflected the highest clinical status (approved for a pancreatic or neuroendocrine indication 1.0, other cancer 0.8, non-cancer 0.5; Phase III/II/I 0.6/0.4/0.25; preclinical 0.1). P combined |log2FC| and −log10 FDR (each capped at 3 and weighted equally), taking the better cohort, with +0.10 for same-direction change in both cohorts. T was assigned by keyword matching of pathway and protein annotation (core cancer pathways 1.0, other cancer-related processes 0.7, other 0.4, unannotated 0.2). D was 1.0 when the drug action opposed the observed change, 0.5 when unknown, and 0 when discordant. Each drug was scored by its best target, and the top 20 were reported. For stability, the exponents were drawn 1,000 times from a Dirichlet distribution with mean equal to the base weights (seed 42). For each drug we recorded the percentage of draws in which it stayed in the top 20 (Figure 5B).

### 4.10. Software and data availability

Analyses were performed in Python 3.14 using pandas, NumPy, SciPy, scikit-learn, GSEApy, matplotlib, seaborn, matplotlib-venn and NetworkX, and in GraphPad Prism 11. The workflow schematic in Figure 1A was created with BioRender.com. The mass spectrometry proteomics data have been deposited to the ProteomeXchange Consortium via the PRIDE partner repository [61] with the dataset identifier PXD084822.

## 5. Conclusions

Label-free proteomic profiling of non-tumor, inflamed and neoplastic human pancreas showed that pancreatic NET and PDAC share a pronounced loss of the exocrine secretory program and a gain of collagen-rich extracellular matrix, while retaining distinct lineage-specific signatures. Using acute pancreatitis as an explicit exclusion filter left 140 NET-specific, 74 PDAC-specific and 12 shared proteins, of which only a minority carry existing pharmacology. Direction-aware matching reduced 99 annotated protein-drug pairs to 17 directionally corrective ones built on seven targets, and multi-evidence scoring produced a ranking of 20 DrugCentral-annotated drugs, of which the 16 highest-ranked were stable to random re-weighting, headed by estramustine phosphate, CFTR modulators, beta-elemene, corticosteroid-PLA2G1B pairs, taxanes and proteasome inhibitors. The value of this framework lies in its transparency and in the explicit, testable hypothesis it generates; the drugs it ranks are starting points for orthogonal validation and functional testing in larger, demographically matched cohorts, not conclusions about clinical efficacy.

## Author Contributions

Max Shen: Data curation, Investigation, Methodology, Writing, and original draft. Jennifer Lee: Data curation, Methodology, Writing, and review & editing. Yan Li: Investigation, Methodology, Writing, and review & editing. Long Jin: Conceptualization, Methodology, Writing, and review & editing. Gopi Kolluru: Conceptualization, Methodology, Writing, and review & editing. Christopher G. Kevil: Conceptualization, Methodology, Writing, and review & editing. Xinggui Shen: Conceptualization, Supervision, Writing, and review & editing. All authors have read and agreed to the published version of the manuscript.

## Acknowledgments

This research was supported by an Institutional Development Award (IDeA) from the National Institute of General Medical Sciences of the NIH under grant number P20GM121307 to G.K.K and C.G.K.

## Conflicts of Interest

The authors declare no conflicts of interest.

## Notes

### Competing Interest Statement

The authors have declared no competing interest.

