## supplemental figures for "Direction-aware drug repurposing from inflammation-filtered tissue proteomics in pancreatic NET and PDAC"

### **Supplementary Figures**:

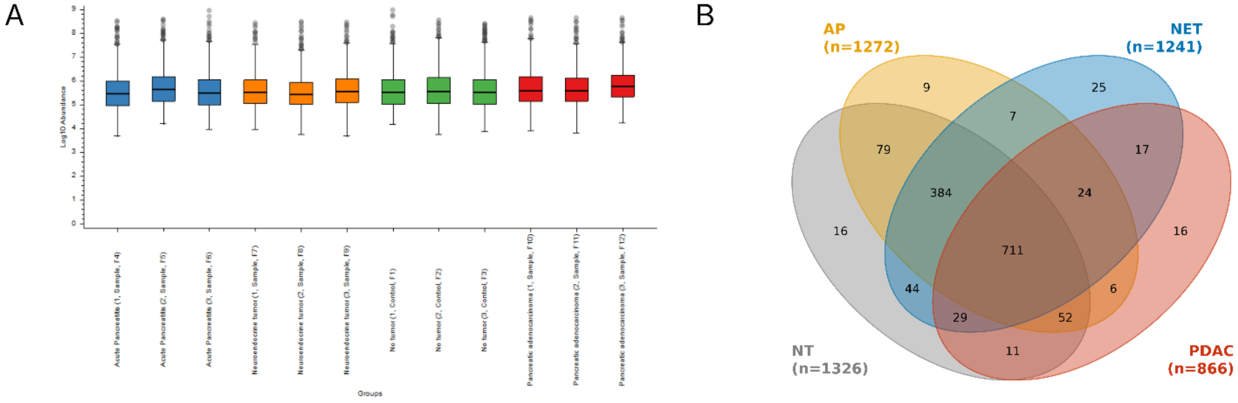



C

| | NT | AP | NET | PDAC |
|---|---|---|---|---|
| Sex, n (%) | | | | |
| Female | 33 | 33 | 67 | 0 |
| Male | 67 | 67 | 33 | 100 |
| Age, years | | | | |
| Mean | 29.67 | 24.33 | 39.33 | 69.67 |
| Median | 26 | 27 | 31 | 70 |
| Age group, n | | | | |
| 18-44 | 2 | 3 | 2 | 0 |
| ≥45 | 1 | 0 | 1 | 3 |
| TNM classification | | | | |
| T | - | - | T3, T1, T2 | T2, T2, T3 |
| N | - | - | N0, N0, N1 | N1, N0, N1 |
| M | - | - | Mx, Mx, Mx | Mx, Mx, Mx |

**Figure S1. Quality control, proteome overlap and clinicopathological characteristics.** (A) Box plots of normalized log10 protein abundance per sample (AP, blue; NET, orange; NT, green; PDAC, red). (B) Venn diagram of proteins identified per group. (C) Clinicopathological characteristics of the cases.

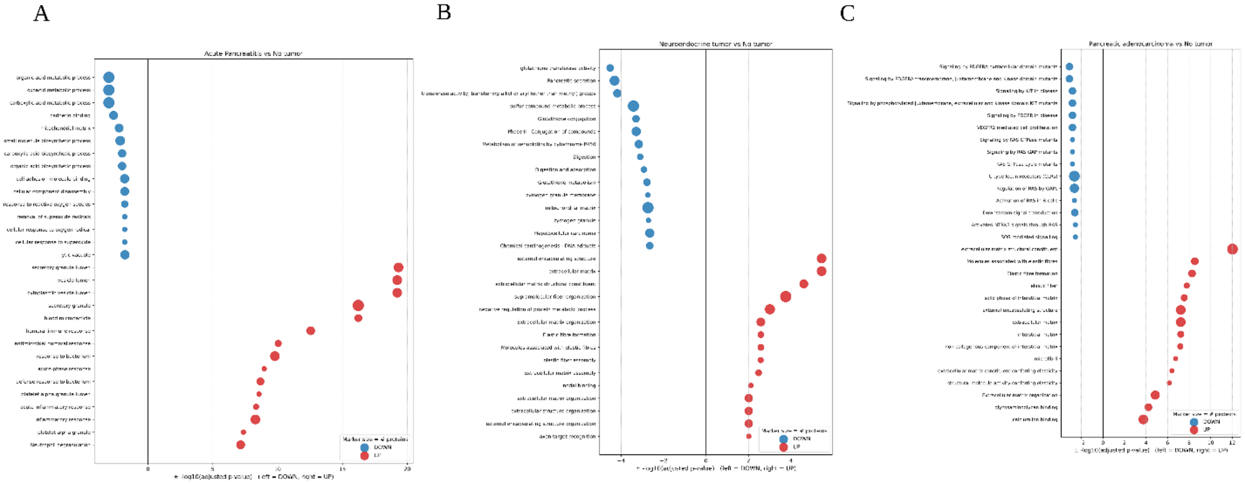



**Figure S2. Signed over-representation analysis versus NT.** Top enriched terms for (A) AP, (B) NET and (C) PDAC. Dot size, number of differentially expressed proteins; x axis, signed -log10 adjusted P (left, down, blue; right, up, red).

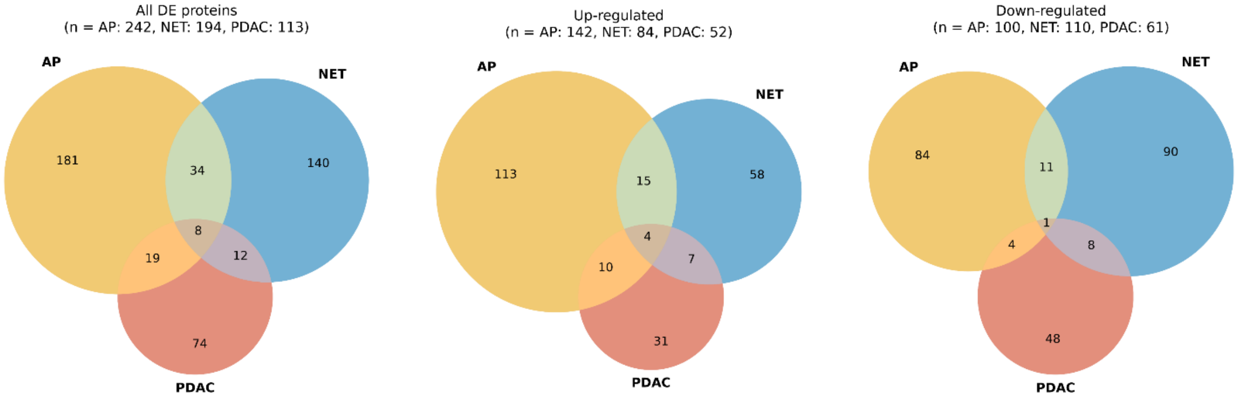


**Figure S3. Venn diagrams of differentially expressed proteins among AP, NET and PDAC versus NT.** All (left), up-regulated (middle) and down-regulated (right) proteins.

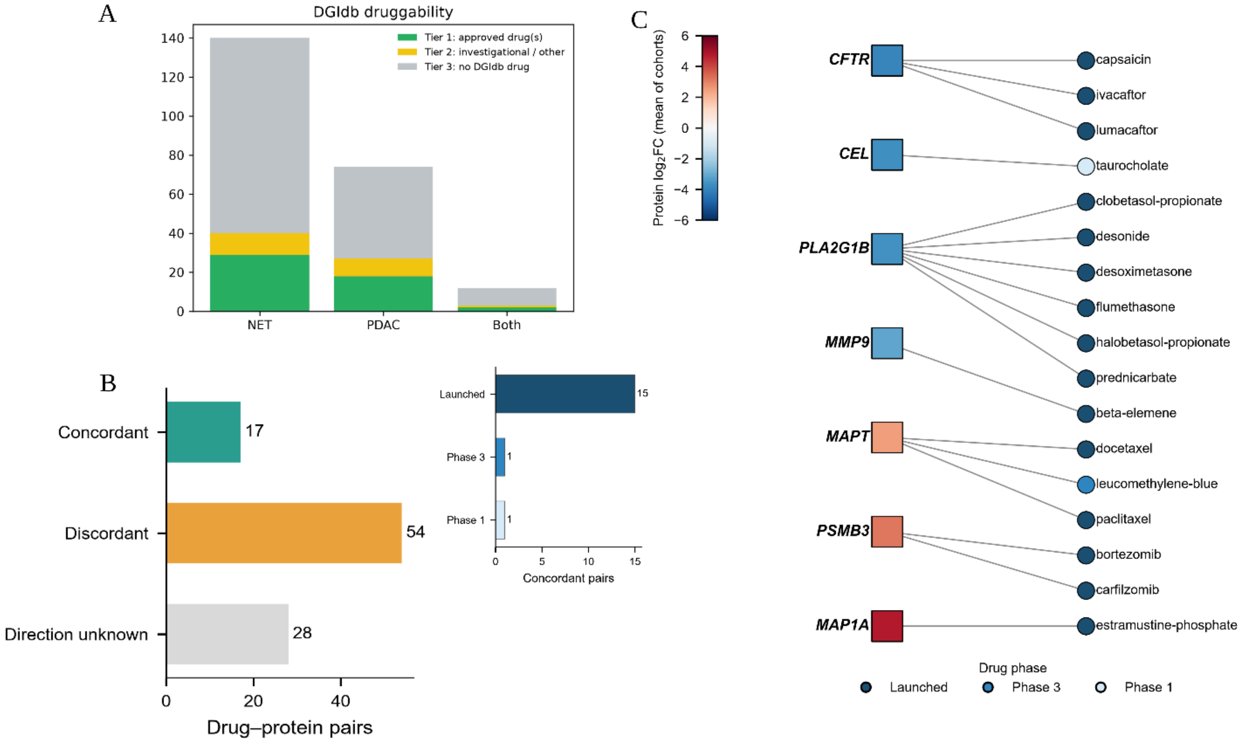


**Figure S4. Pathway-level analysis of NET versus NT.** (A) Row-z-scored GSVA heatmap (Hallmark sets and NET signatures). (B) Top 20 gene sets by absolute NES from pre-ranked enrichment analysis; color, -log10(FDR + 1e-4).

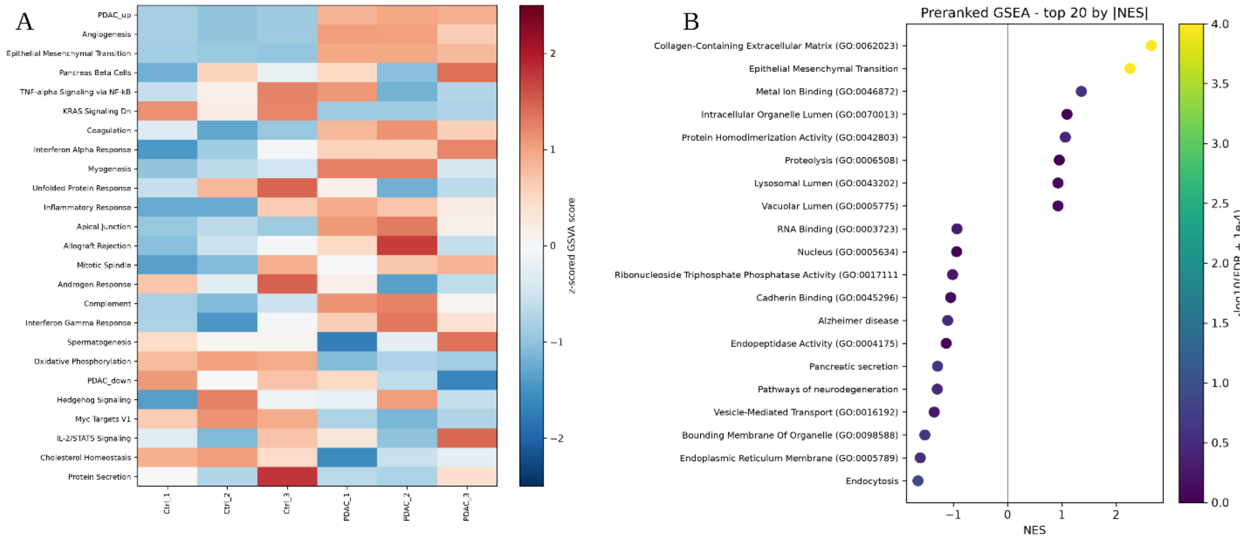



**Figure S5. Pathway-level analysis of PDAC versus NT.** (A) Row-z-scored GSVA heatmap (Hallmark sets and PDAC signatures). (B) Top 20 gene sets by absolute NES from pre-ranked enrichment analysis; color, -log10(FDR + 1e-4).

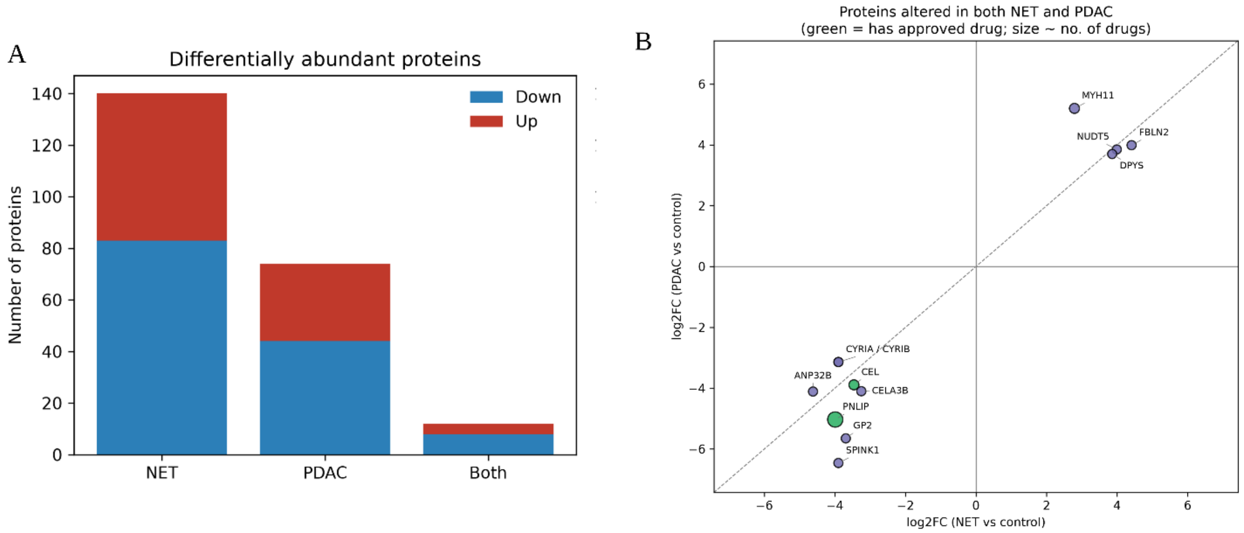



**Figure S6. Tumor-specific differentially expressed proteins.** (A) Numbers in NET, PDAC and both (down, blue; up, red). (B) Log2 fold change versus NT of the 12 shared proteins; dashed line, identity. Green, at least one approved drug; symbol size, number of drugs.

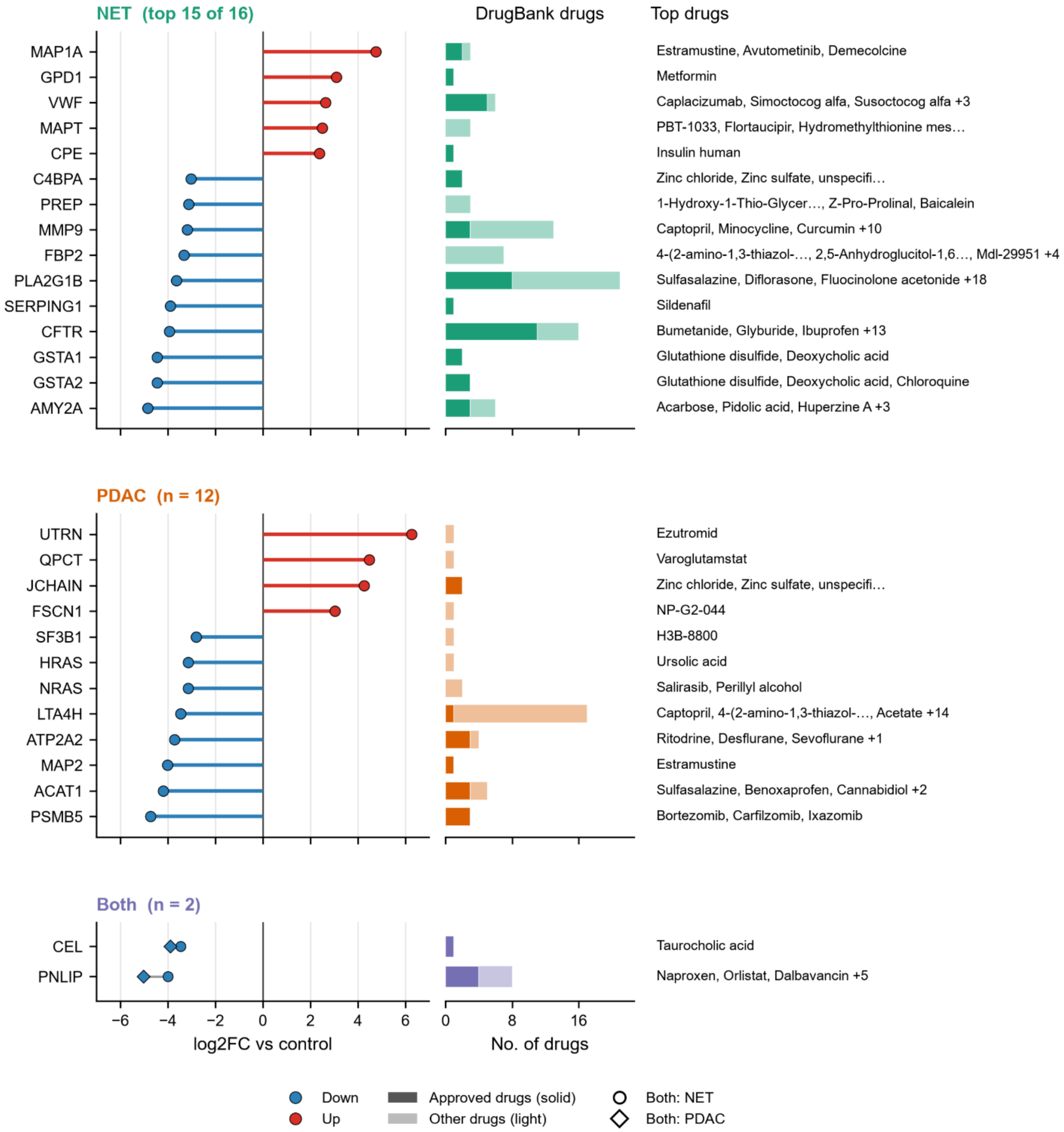



**Figure S7. Druggable tumor-specific proteins, their regulation and annotated drugs.** Proteins with at least one DrugBank interaction (NET, top 15 of 16; PDAC; both). Left, log2 fold change versus NT (in "Both", circles NET, diamonds PDAC). Middle, number of approved (solid) and other (light) drugs. Right, drug names (+n, further drugs).

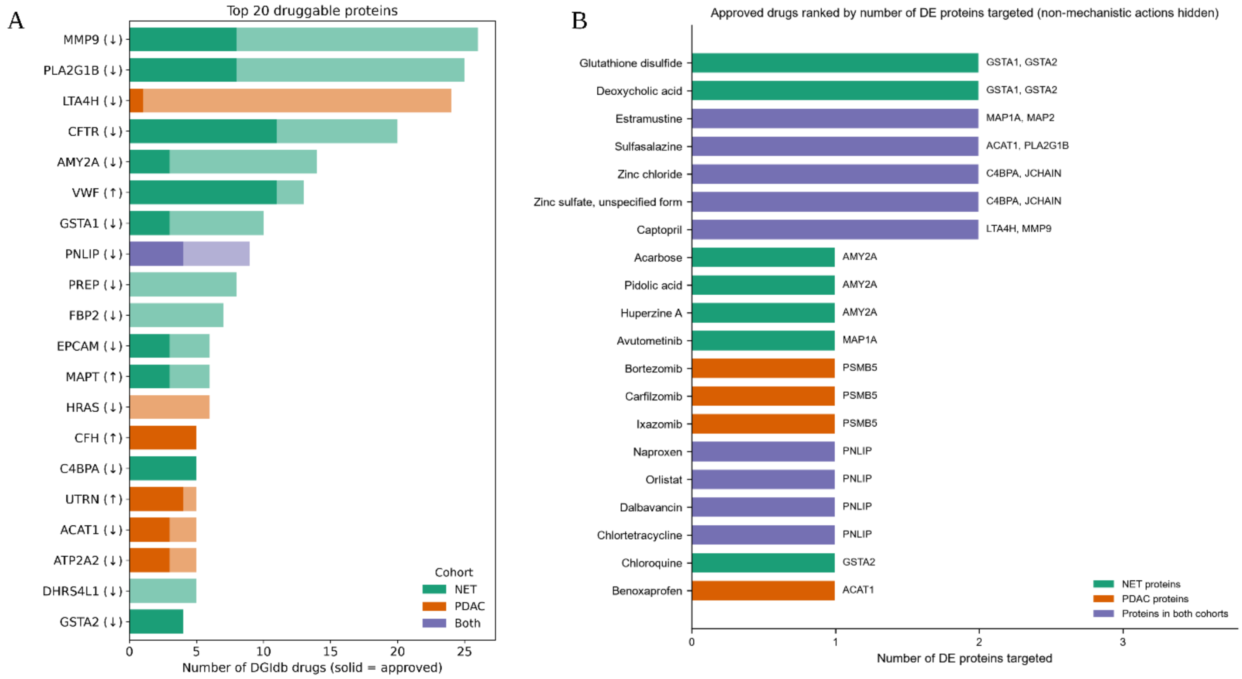



**Figure S8. Drug-target landscape of the tumor-specific proteins in DGIdb.** (A) The 20 proteins with the most annotated drugs (solid, approved; light, other); color, cohort; arrow, direction of change. (B) Approved drugs ranked by the number of differentially expressed proteins they target.

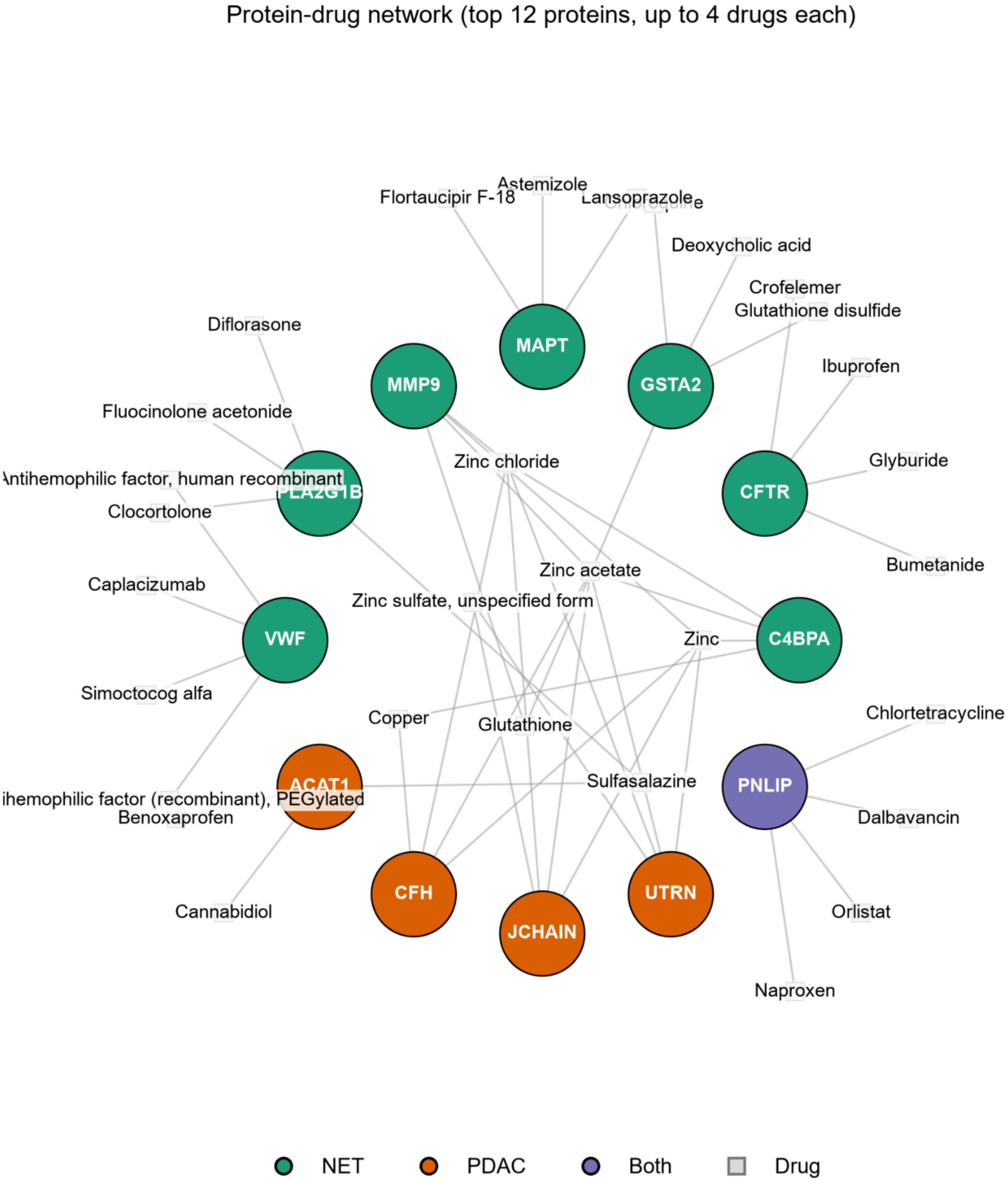


**Figure S9. Protein-drug interaction network for highly druggable tumor-specific proteins.** Twelve proteins (circles; NET, green; PDAC, orange; both, purple), each with up to four drugs (squares).

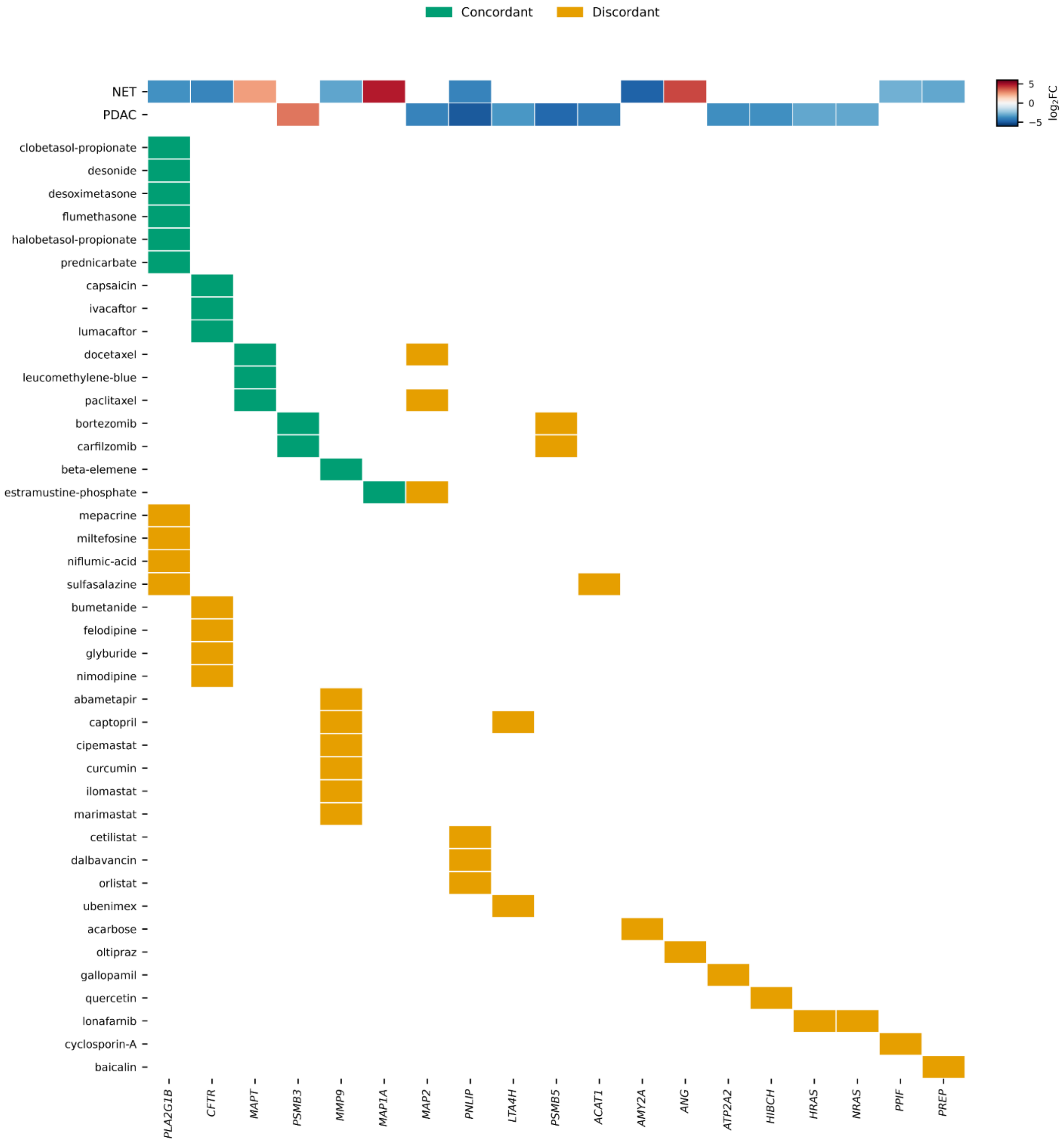


**Figure S10. Concordance between annotated drug action and measured protein change.** Drugs (rows) versus differentially expressed targets (columns): green, concordant; orange, discordant; drugs without an annotated mechanism omitted. Top rows, target log2 fold change in NET and PDAC (blue, decreased; red, increased; blank, not altered).
